# Arginine supplementation gates infection-induced brain tau pathology and suppresses Alzheimer’s progression in multiple mouse models

**DOI:** 10.64898/2026.12.12.773285

**Authors:** Qiushuang Wu, Vladislav Iakimov, Lara M. Seydlitz, Bryan M. P. Valverde, Alon Millet, Jose Henrique Ledo, Sohail F Tavazoie

**Affiliations:** Laboratory of Systems Cancer Biology, The Rockefeller University, New York, NY 10065, USA; Institute for Behavioral Genetics, University of Colorado Boulder, Boulder, CO 80309, USA; Department of Integrative Physiology, University of Colorado Boulder, Boulder, CO 80309, USA

## Abstract

Infection is linked to Alzheimer’s disease (AD) risk, but whether this interaction is metabolically modifiable is unknown. We found that peripheral influenza or E. coli infection activated brain interferon signaling and induced tau phosphorylation and oligomerization persisting three weeks after infection recovery. Repeated influenza infection accelerated AD progression in mice. Myeloid Arginase1 deletion or 2% oral arginine supplementation suppressed infection morbidity and attenuated brain tau pathology. Because arginine also declines with age and in AD, we tested the impact of arginine on specific-pathogen-free (SPF) mice. Oral arginine supplementation delayed cognitive and motor decline and reduced amyloid and tau pathology in amyloid-, *APOE4*- and tau-driven models, in preventive and therapeutic treatment settings. Arginine supplementation enhanced MHC-II translation, shaped neuronal synaptic and cholesterol programs. Arginine also drove astroglia lysosome-dependent amyloid-β degradation. Given its brain-protective effects during infection and beyond, arginine supplementation warrants clinical evaluation for AD prevention and treatment.

## Introduction

Peripheral infection and systemic inflammation have been implicated as environmental contributors to AD risk and progression^1-3^. Vaccination against multiple pathogens has also been shown to protect against AD onset^4,5^. Moreover, genetic variants of APOE, the strongest common genetic risk factor for late-onset AD, have been shown to differentially impact immune responses and survival upon viral infection^6^. Acute infections can induce systemic cytokine responses that have been reported to signal to the brain and activate neuroinflammatory pathways^7^. Amyloid-β^8^ and tau^9^ have been proposed to participate in innate immune responses, raising the possibility that infection-associated immune activation may transiently or chronically influence AD-related protein pathology^10^. A prior study revealed that Pseudomonas aeruginosa infection can increase brain tau phosphorylation within the acute phase of infection^11^. What remains unknown is whether such changes could persist after the infection clears and act as a durable substrate for AD pathogenesis, whether evolutionarily distant pathogens converge on the same response, and most importantly, whether this peripheral infection-induced brain response can be prevented.

Alzheimer’s disease (AD) is the most common neurodegenerative disorder and is biologically defined by amyloid-β and tau pathology, accompanied by progressive neuronal dysfunction and alterations in neuroimmune responses^12-14^. Although aging is the strongest risk factor for AD, disease susceptibility and progression are also influenced by genetic and systemic factors, with *APOE4* representing the strongest common genetic risk allele for late-onset AD^15,16^. Recent anti-amyloid therapies have demonstrated clinical benefits in selected patients^17^; however, their associated adverse effects and limited accessibility underscore the need for additional therapeutic strategies. Emerging evidence suggests that systemic metabolic states modulate amyloid and tau pathology and immune function, but the mechanisms by which these interactions influence AD susceptibility and progression remain incompletely understood.

Amino acid availability is increasingly recognized as a contributor to aging, immunity, and related disorders. Among amino acids, arginine is of particular interest because it regulates immune function^18^, nitric oxide production^19^, polyamine metabolism^20^, and protein translation^21,22^. Arginine, a semi-essential amino acid, is derived from endogenous synthesis, protein turnover, and dietary intake. Arginine levels decline with aging^23^. Moreover, reduced arginine availability and altered arginine metabolism have been observed in AD patients^24^ and AD mouse models^25^. These observations suggest that arginine limitation may contribute to AD progression. However, whether restoring arginine availability can modify amyloid or tau pathology and behavioral decline in AD models remains unknown.

Our prior work identified arginine availability as a regulator of codon-dependent translation. We observed that increased extracellular arginine can increase intracellular arginyl-tRNA levels and enhance translation of transcripts enriched in arginine codons^21,22^. We identified MHC-I as a highly arginine-rich gene, whose translation is enhanced by dietary arginine supplementation, enabling increased antigen presentation and host defense during respiratory viral infection^22^. However, peripheral infections relevant to AD risk are not limited to viruses. Bacterial infections engage distinct immune pathways, including MHC-II-dependent presentation of extracellular antigens by professional antigen-presenting cells. Whether arginine availability also regulates MHC-II-associated antigen presentation and thereby modulates bacterial infection-induced brain pathology remains unknown.

Here, we employed acute non-neurotropic influenza virus (H1N1 A/PR/8/34) and E. coli infection as models to determine whether peripheral infection can influence brain pathology, and whether that influence is metabolically modifiable. We observed that peripheral infection by either pathogen induces interferon signaling within the brain and increases tau phosphorylation and aggregation, and that this pathology persists beyond the acute stage of infection. Multiple rounds of influenza infection accelerated the onset of AD-associated symptoms in 5xFAD*;APOE4* mice. Increasing arginine availability, either genetically through myeloid Arginase1 deletion or through dietary supplementation at a clinically viable dose, reduced infection morbidity, enhanced MHC-II expression, and attenuated infection-induced brain tau pathology. Because arginine also declines in AD and with aging, and microbial exposure occurs throughout life, even in specific-pathogen-free (SPF) mice, we next asked whether arginine supplementation could benefit AD models in the absence of experimentally introduced infection. Oral arginine supplementation delayed cognitive and motor decline and reduced amyloid and tau pathology in multiple genetically driven AD mouse models and provided benefit in preventive and therapeutic treatment settings. Arginine also enhanced astrocyte-mediated amyloid-β degradation, altered central cholesterol handling, and preserved neuronal markers and synaptic programs. These cell-autonomous effects revealed that arginine can also act through routes beyond infection control. Together, these findings identify arginine availability as a modifiable metabolic determinant of AD progression.

## Results

### Peripheral infection induces acute brain tau hyperphosphorylation and aggregation

We sought to determine whether peripheral infection is sufficient to induce molecular changes associated with neurodegenerative pathology in the brain. To do this, we infected C57BL/6J mice with a non-neurotropic influenza virus (A/PR/8/34) and profiled brain transcriptomics by RNA sequencing. Brains were collected at day 6 post-infection, the peak of systemic disease severity as indicated by body-weight loss (Fig. S1A). Gene ontology analysis revealed robust activation of interferon-associated pathways in infected brains, together with upregulation of canonical interferon-stimulated genes (ISGs) (Fig. 1A). Consistent with this, western blot analysis showed increased levels of both total and phosphorylated STAT1 protein (Fig. 1B), indicating activation of interferon signaling in the brain following peripheral infection.

**Figure 1.**
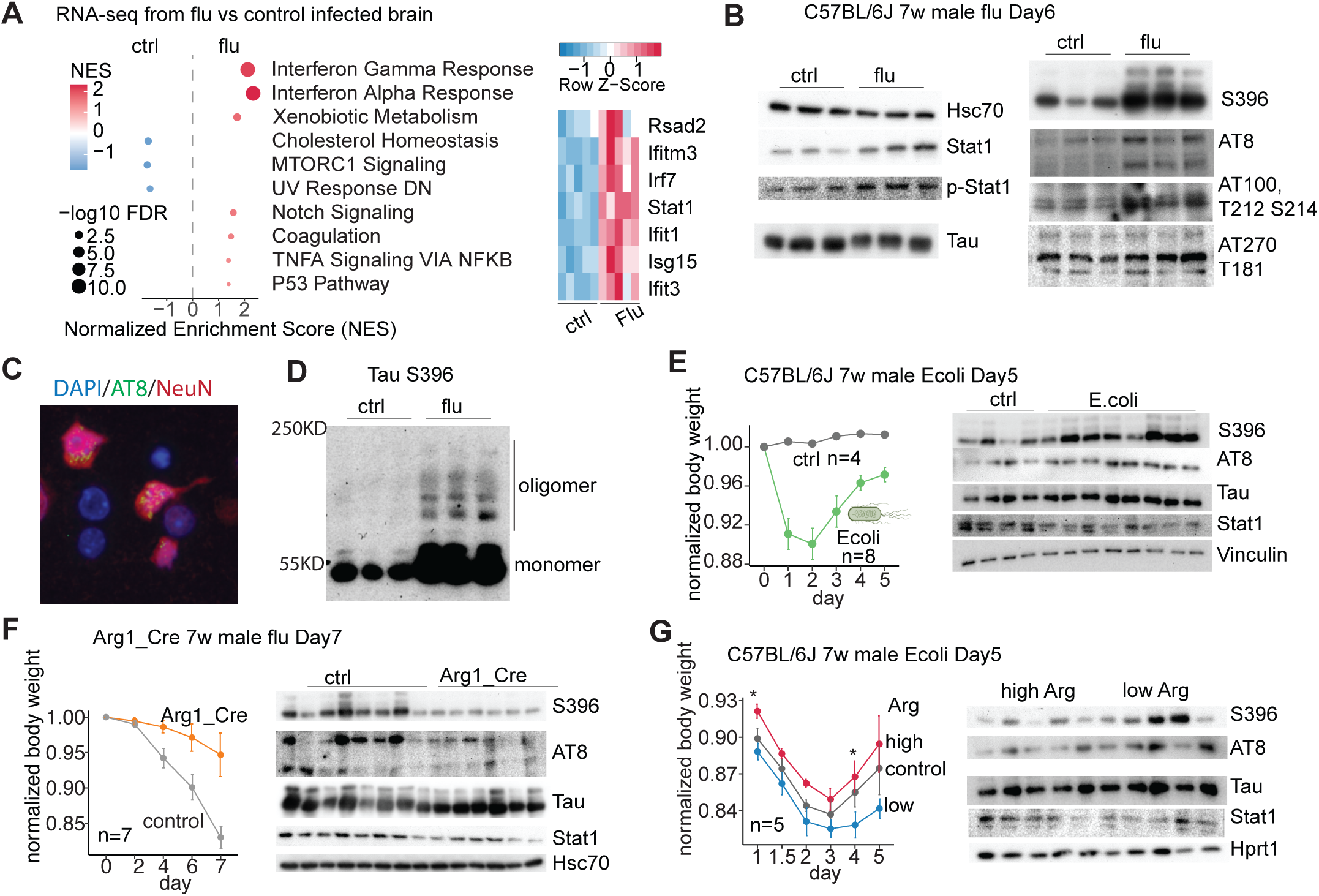
Dietary arginine suppresses peripheral infection-induced tau pathology in the brain. **(A)** Gene set enrichment analysis using MSigDB Hallmark gene sets, with representative heatmap, of mRNA-sequencing data obtained from brains of control and influenza-infected 7-week-old male C57BL/6J mice at day 6 post-infection, revealing induction of interferon-associated pathways and interferon-stimulated genes. n =3. **(B)** Western blot analysis of brain lysates for total and phosphorylated STAT1, and for tau phosphorylation at AD-related epitopes (Ser396; AT8, Ser202/Thr205; AT100, Thr212/Ser214; AT270, Thr181) following influenza infection in 7-week-old male C57BL/6J mice at day 6 post-infection. n=3. **(C)** Representative immunofluorescence image showing AT8-positive p-tau signal in NeuN-positive neurons after influenza infection. **(D)** Native gel Western blot showing higher-molecular-weight p-tau S396 species following influenza infection; molecular weight markers indicate migration position and do not report native mass. **(E)** Body-weight quantification and brain lysate Western blot analysis from E. coli-infected 7-week-old male C57BL/6J mice at day 5 post-infection. **(F)** Body-weight quantification curves and brain lysate Western blot analysis from influenza-infected control and myeloid Arginase1-deficient 7-week-old male mice at day 7 post-infection. **(G)** Body-weight quantification curves and brain lysate Western blot analysis from E. coli-infected 7-week-old male C57BL/6J mice under different dietary arginine conditions, at day 5 post-infection. Hsc70, Vinculin, and Hprt1 served as loading controls as indicated on each blot.

To determine whether infection also induces molecular changes relevant to AD pathology, we quantified tau phosphorylation in the brain. Total tau levels remained largely unchanged following influenza infection. However, tau exhibited a shift toward higher apparent molecular weight (Fig. 1B), suggesting altered post-translational modification. Consistent with this, phosphorylation of tau at multiple AD-relevant epitopes^26^, including Ser396, AT8, AT270, and AT100, became increased in infected brains (Fig. 1B). Immunofluorescence staining using the AT8 antibody revealed that the flu-induced p-tau signal predominantly localized to neurons (Fig. 1C). Because hyperphosphorylated tau is prone to self-assembly, we next asked whether infection-induced p-tau transitioned into higher-order molecular species. Native gel analysis revealed that a subset of phosphorylated tau accumulated in higher-molecular-weight assemblies following influenza infection (Fig. 1D). However, we did not detect robust Thioflavin-S (Thio-S) positivity, which marks mature aggregates (Fig. S1B). These findings reveal that peripheral influenza infection is sufficient to induce early tau assembly states in the brains of wildtype C57BL/6J mice.

We next sought to determine whether bacterial infection could also elicit infection-induced brain tau pathology. Using an acute systemic infection model whereby E. coli is introduced via intraperitoneal injection into C57BL/6J mice, we observed increased brain p-tau at 5–6 days post-infection (Fig. 1E), indicating that peripheral infections by evolutionarily distant pathogens can induce AD-associated tau pathology in the brain.

### Arginine protects against peripheral infection-induced brain tau hyperphosphorylation

We had previously found that supplementation of dietary arginine could counter the depletion of tissue arginine levels caused by secretion of myeloid-cell derived arginase, which becomes induced in the setting of viral infection. Myeloid arginase was found to deplete tissue arginine levels and thereby cause depletion of cellular arginyl-tRNAs^22^. Arginyl-tRNA depletion caused ribosomal stalling at arginine codons and repressed translation of arginine-enriched transcripts, such as MHC-I. Dietary arginine supplementation was found to counter arginase-mediated arginine depletion and enhance codon-dependent MHC-I translation and improve anti-influenza immunity^22^. Increased arginine bioavailability has also been shown to enhance T cell function, as arginine limitation can impair T cell metabolic function^27^. Based on this prior work, we hypothesized that increasing arginine bioavailability may prevent influenza-induced brain tau pathology by improving anti-viral immunity. To test this, we infected control or myeloid Arginase1-deficient mice with influenza virus. Consistent with the previously observed improvements in influenza mortality and morbidity caused by increased arginine bioavailability, Arginase1-deficient mice infected with influenza exhibited reduced brain STAT1 activation and reduced p-tau accumulation compared with control mice (Fig. 1F). Dietary arginine supplementation at a clinically viable dose (2% arginine hydrochloride in drinking water) similarly attenuated infection-induced brain p-tau (Fig. S1C). Together, these findings reveal that increasing arginine availability either through genetic or dietary supplementation approaches reduces peripheral infection severity and is associated with repressed downstream interferon signaling and tau pathology in the brain.

Because bacterial and viral infections rely on distinct antigen-presentation pathways, we asked whether arginine availability could also regulate immune mechanisms relevant to bacterial infection. Whereas MHC-I presents intracellular antigens derived from viruses or transformed cells, MHC-II presents extracellular antigens to CD4 T cells through antigen-presenting cells. MHC-II molecules consist of α and β chains. Analysis of the β-chain coding sequence revealed enrichment for arginine codons, similar to our prior observations in MHC-I (Fig. S1D). Consistent with this codon bias, arginine restriction reduced cell-surface MHC-II levels in mouse bone marrow-derived dendritic cells (Fig. S1E). This arginine-restriction-induced MHC-II protein modulation mirrored our prior observations of MHC-I modulation by arginine^22^. Dietary arginine supplementation protected mice from E. coli-induced body-weight loss, indicating reduced systemic disease severity (Fig. 1G). Importantly, arginine supplementation also attenuated E. coli-induced brain p-tau accumulation (Fig. 1G). These findings extend arginine-dependent regulation of antigen-presentation machinery from MHC-I to MHC-II and reveal that arginine availability can protect the brain from peripheral infection-induced tau pathology caused by both viral and bacterial infections.

### Peripheral infection induces persistent brain tau pathology and accelerates AD progression

To investigate whether peripheral infection could elicit sustained effects beyond the acute phase, we next assessed brain changes following recovery from E. coli infection, once body weight had returned to baseline. In 7-week-old C57BL/6J mice, AT8 tau phosphorylation remained persistently elevated in the brain three weeks after E. coli infection (Fig. 2A, S2A). Native gel analysis showed that most AT8-positive tau was in the oligomeric form (Fig. 2A). Compared with controls, E. coli-recovered mice had more total AT8-positive oligomers and more higher-order aggregates, including species larger than 200 kDa, while monomeric AT8-tau stayed at similar levels (Fig. 2A). We next assessed the impact of infection on AD pathology in genetically engineered models of AD bearing the Tau P301S allele (tauopathy model), 5xFAD (a model of APP/PSEN1-driven amyloidosis), and APOE4 (the strongest common late-onset AD risk allele). We observed a similar retention of AT8 after E. coli recovery in 20-week-old Tau P301S mice, and arginine supplementation attenuated this response (Fig. 2B). In 20-week-old *APOE4*;5xFAD mice, tau phosphorylation remained elevated following E. coli infection recovery, without a detectable change in Aβ42 aggregation (Fig. S2B, C). RNA-seq analysis of brains from these *APOE4*;5xFAD E.coli-infected mice (Fig. S2D) revealed enrichment of pathways related to inflammatory responses, cholesterol homeostasis, and the unfolded protein response, all of which have been implicated in AD pathogenesis and progression.

**Figure 2.**
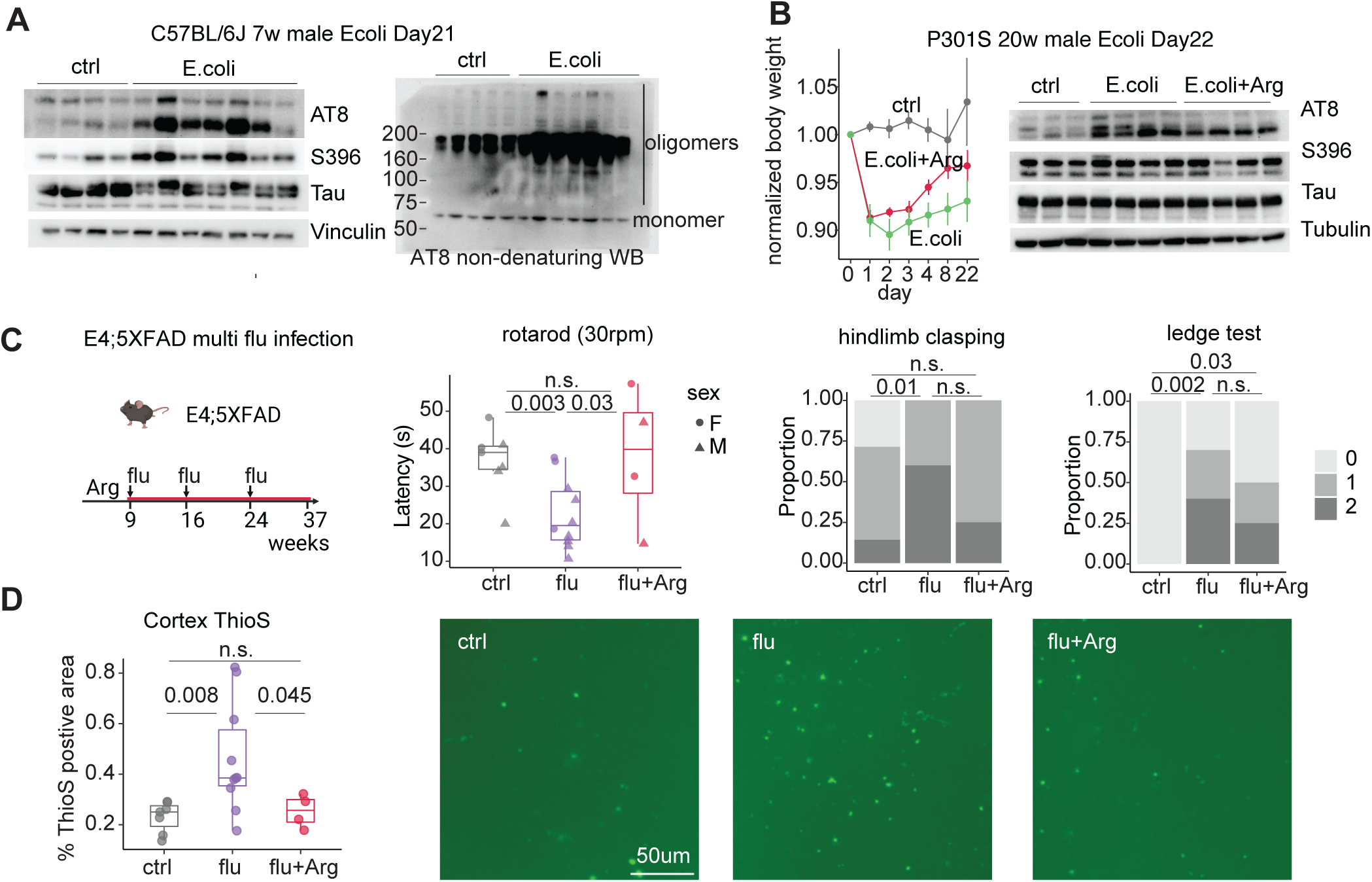
Peripheral infection induces persistent brain tau pathology and accelerates AD progression. **(A)** Brain lysate Western blot and non-denaturing AT8 analysis from E. coli-infected 7-week-old male C57BL/6J mice at 21 days post-infection. **(B)** Body weight quantification and brain lysate Western blot analysis from E. coli-infected 20-week-old male P301S tau transgenic mice, with or without arginine supplementation, at 22 days post-infection. **(C)** Schematic of the repeated-infection paradigm and motor behavior assessment by rotarod latency (30 rpm), ledge test score and hindlimb clasping score in *APOE4*;5xFAD mice given three rounds of influenza infection at 9, 16 and 24 weeks of age and assessed at 37 weeks. Both sexes were used and are indicated by symbol shape; ctrl n=4, flu n= 10, flu+Arg n=4. **(D)** Cortex Thio-S staining of mice from C, with representative images (right); scale bar, 50 µm.

To determine whether peripheral infection could impact behavioral outcomes in addition to its molecular effects on tau pathology, we infected *APOE4*;5xFAD mice with multiple rounds of influenza. Mice subjected to three rounds of influenza infection displayed impaired motor function at approximately 8.5 months of age, as assessed by rotarod, hindlimb clasping, and ledge tests (Fig. 2C). Arginine supplementation partially reversed this infection-induced phenotype as rotarod performance in arginine-supplemented infected mice was significantly improved relative to infected controls and no longer differed from uninfected controls, whereas hindlimb clasping and ledge scores showed a trend towards improvement over infected controls (Fig. 2C). Consistent with the behavioral changes, influenza infection increased cortical amyloid burden as assessed by Thio-S staining, and arginine supplementation reduced this burden (Fig. 2D). These findings reveal that peripheral infection can increase tau pathology in the brain and accelerate AD-associated pathology, and that arginine supplementation can partially rescue this phenotype.

### Early dietary arginine supplementation delays amyloid- and tau-driven disease progression

We next sought to determine whether arginine supplementation could confer protection against AD-associated pathology and behavioral outcomes during the lifespan of mice in the absence of experimentally introduced infection (specific pathogen-free conditions). We reasoned that lifelong exposure to pathogens, such as murine norovirus, Helicobacter spp, and others, is endemic to animal facilities and may contribute to AD-associated pathology during the lifespan of animals. Moreover, because arginine levels decline with aging and are reduced in AD patients, we reasoned that arginine limitation may also contribute to AD disease progression independent of its detrimental effects on the brain during acute infection. We first sought to determine whether supplementing arginine before disease onset could delay development of AD-associated behaviors and pathology in mice housed under specific pathogen-free conditions. In this prevention strategy, we provided 2% L-arginine hydrochloride in the drinking water to humanized 5xFAD;*APOE3* mice^28^ before the onset of overt behavioral impairment at 7 weeks of age (Fig. 3A). These mice harbor 3 human mutations in the amyloid precursor protein (APP) and 2 human mutations in presenilin 1 (PSEN1), which drive increased cerebral Amyloid-beta 42 (Aβ42) peptide accumulation and amyloid plaque deposition. When assessed at 6 months, when behavioral deficits typically emerge^29^, mice receiving arginine supplementation showed markedly improved cognitive performance, including enhanced object recognition memory in the novel object recognition test^30^ (Fig. 3B), and enhanced spatial memory in the spontaneous T-maze test^31^ (Fig. 3C). These findings indicate that early arginine supplementation preserves cognitive function during the initial phase of disease progression in the 5xFAD;*APOE3* model.

**Figure 3.**
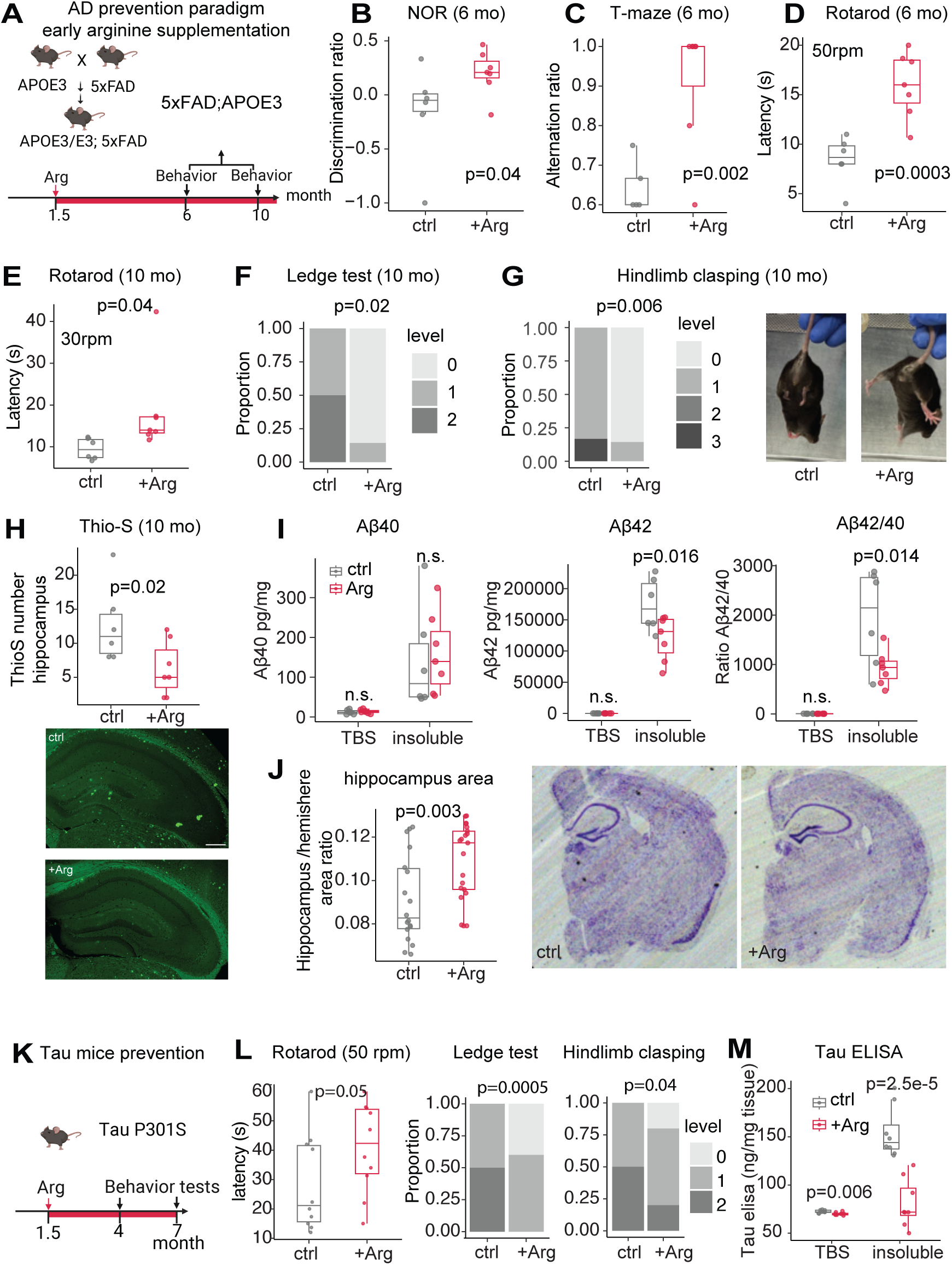
Early dietary arginine supplementation slows disease progression in amyloid- and tau-driven models. **(A)** Schematic depicting the experimental protocol for dietary arginine supplementation in an AD prevention paradigm in 5xFAD;APOE3 mice, treated from 7 weeks of age until 10 months of age. (B) Novel object recognition (NOR) discrimination ratio at 6 months in arginine-supplemented versus control mice. (C) Spontaneous T-maze alternation ratio at 6 months. (D) Rotarod latency at 6 months (50 rpm). (E) Rotarod latency at 10 months (30 rpm). (F) Ledge test score at 10 months. (G) Hindlimb clasping score at 10 months, with representative images (right). For F and G, higher scores indicate worse motor performance. (H) Thio-S staining of the hippocampus, quantified as plaque number, with representative images (right). (I) ELISA quantification of Aβ40, Aβ42, and the Aβ42/Aβ40 ratio in TBS-soluble and insoluble brain fractions. (J) Quantification of the hippocampal-to-hemispheric area ratio for individual mice, with representative histological sections shown, 3 slides per animal. (K) Schematic depicting the experimental protocol for AD prevention in P301S tauopathy mice by dietary arginine supplementation starting at 7 weeks and continuing until 7 months of age. (L) Motor coordination at 4 months of age assessed by rotarod (30 rpm), ledge test, and hindlimb clasping; ctrl n =10, + Arg n=9. (M) Tau ELISA of TBS-soluble and insoluble fractions from control or arginine-supplemented P301S tauopathy mice at 7 months of age. Statistics: one-tailed unpaired t-test.

We next asked whether arginine supplementation could also protect against motor dysfunction during AD progression. Arginine-treated 5xFAD;*APOE3* mice displayed improved motor coordination, remaining on the rotarod for longer durations than control mice at 6 months of age (Fig. 3D). These benefits persisted at 10 months, when arginine-treated mice continued to show improved performance in the rotarod (Fig. 3E), ledge test (Fig. 3F), and hindlimb clasping assays (Fig. 3G). Thus, dietary arginine supplementation protects against both cognitive and motor decline in *5x*FAD*;APOE3* mice.

To determine whether these behavioral benefits were accompanied by reduced amyloid pathology, we performed Thio-S staining, which marks amyloid-β aggregates. Arginine-treated mice exhibited reduced Thio-S-positive amyloid burden in the hippocampus (Fig. 3H). Consistently, biochemical analysis of the TBS-soluble and insoluble fractions of brain hemispheres revealed that in the insoluble fraction, arginine-treated mice harbored reduced Aβ42 levels (misfolding- and oligomerization-prone) and a reduced ratio of the Aβ42 relative to the Aβ40 (less-aggregative) peptide (Fig. 3I). Moreover, arginine-treated mice retained a greater hippocampal area compared to control 5xFAD;*APOE3* mice (Fig. 3J), consistent with potential preservation of hippocampal structural integrity. Together, these findings demonstrate that early dietary arginine supplementation delays behavioral decline and reduces amyloid pathology in 5xFAD;*APOE3* mice.

To test whether this protective effect extends to a genetically higher-risk AD context, we performed a parallel prevention study in humanized mice bearing the *APOE4* allele, the strongest known common genetic risk factor for late-onset AD, together with the 5xFAD alleles. *APOE4*;5xFAD mice supplemented with 2% oral arginine at 7 weeks onwards exhibited significantly improved cognitive and motor capacities at 6 months, including enhanced novel object recognition, improved spontaneous alternation in the T-maze, and increased rotarod performance (Fig. S3A–D). These behavioral benefits were also observed at 10 months, with improved T-maze, rotarod, ledge, and hindlimb clasping performance in arginine-treated *APOE4*;5xFAD mice (Fig. S3E–H). These results demonstrate that dietary arginine supplementation delays AD-associated behavioral decline in mice bearing pathogenic common (APOE) and rare (PSEN1/APP) AD driver genetic variants.

Since AD pathology involves not only amyloid-beta plaques that accumulate extracellularly but also tau neurofibrillary aggregates, we examined whether dietary arginine supplementation could suppress disease progression in the P301S^32^ transgenic tauopathy model. These tauopathy mice exhibit early impairments in motor coordination. We began dietary arginine supplementation of these P301S transgenic mice starting at 7 weeks old, before overt motor impairment (Fig. 3K). At 4 months of age, arginine-treated mice showed improved motor function, including enhanced rotarod performance, improved ledge test, and reduced hindlimb clasping (Fig. 3L). Similar benefits were observed at 7 months of age, indicating sustained protection against functional decline (Fig. S3I). Consistent with these behavioral improvements, arginine-treated P301S mice also exhibited markedly reduced tau aggregation in the TBS insoluble fraction by ELISA (Fig. 3M), suggesting attenuation of tau pathology.

### Dietary arginine supplementation after disease onset slows AD progression

A major challenge in AD research is identifying treatments that could provide benefit after disease onset, since most interventions show limited efficacy once pathology is established^12^. To determine whether arginine supplementation could provide benefit in a treatment paradigm, we began arginine supplementation in the drinking water of *APOE4;*5xFAD mice starting at 6 months of age (Fig. 4A), a stage characterized by prominent amyloid deposition, neuronal loss, and behavioral deficits^29^. Prior to treatment initiation, we confirmed the presence of AD-associated pathology and behavioral abnormalities in *APOE4*;5xFAD mice, as evidenced by cerebral amyloid aggregation detected by Thio-S staining (Fig. S4A) and significant behavioral deficits compared with littermate controls (Fig. S4B). After two months on treatment, mice receiving arginine supplementation demonstrated improved motor coordination on the rotarod (Fig. 4B) and enhanced spatial memory in the spontaneous T-maze (Fig. 4C), restoring performance to the pre-treatment baseline, from which it no longer differed significantly (Fig. 4C). Consistent with these behavioral improvements, arginine-supplemented mice also exhibited reduced cortical amyloid aggregates, as demonstrated by Thio-S staining (Fig. 4D). In parallel, immunofluorescence analysis showed increased NeuN-positive cortical area (Fig. 4E) and reduced astrocytic GFAP (Fig. 4F) and microglial Iba1 (Fig. 4G) immunoreactivity, consistent with preservation of neuronal markers and reduced gliosis. Together, these findings reveal that dietary arginine supplementation can also attenuate behavioral decline and AD-related pathology even when initiated after AD-associated disease features emerge.

**Figure 4.**
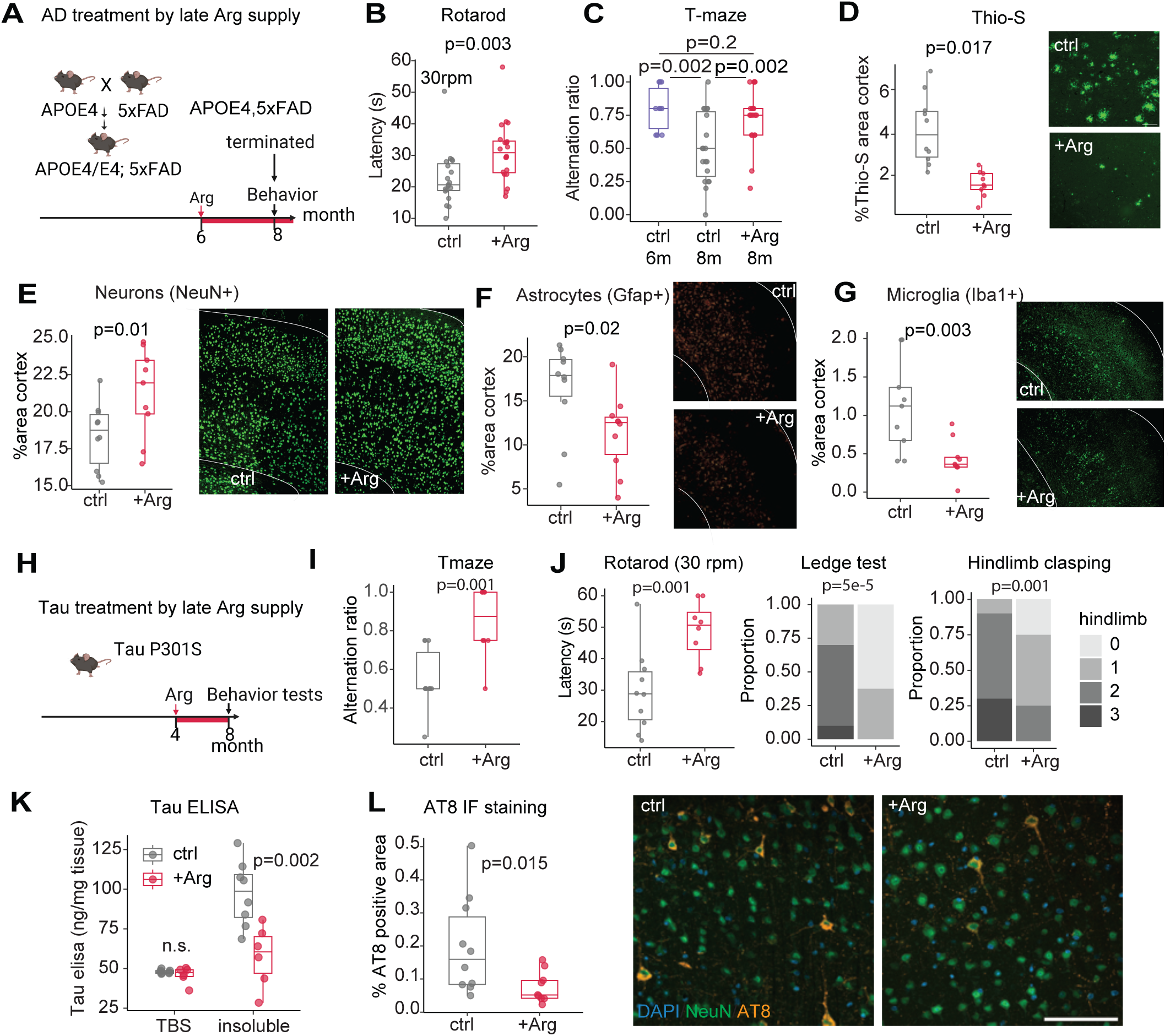
Dietary arginine supplementation after disease onset slows AD progression. **(A)** Schematic of the experimental design for dietary arginine supplementation in an AD treatment paradigm, in which supplementation begins at the late timepoint of 6 months and continues until 8 months of age. **(B)** Rotarod performance (30 rpm) after 2 months of arginine supplementation. **(C)** T-maze alternation ratio after arginine treatment, reflecting changes in working memory, compared with both the 8-month control group and the 6-month pre-treatment baseline. **(D)** Thio-S staining of the frontal cortex, quantified as percent positive area, with representative images (right). **(E)** Quantification and representative immunofluorescence images of NeuN-positive cortical area. **(F)** Quantification and representative immunofluorescence images of GFAP-positive cortical area. **(G)** Quantification and representative immunofluorescence images of Iba1-positive cortical area. For D–G, N = 9 per group, females only. **(H)** Schematic depicting the experimental paradigm in P301S tauopathy mice, with arginine or control supplementation starting at 4 months and continuing until 8 months of age. **(I)** T-maze alternation ratio assessed after treatment termination in control versus arginine-supplemented mice. **(J)** Rotarod performance (30 rpm), ledge test, and hindlimb clasping assessment of mice at 8 months of age; higher scores indicate worse motor performance. For I–L, N = 10 for control and N = 8 for the arginine group, males only. **(K)** Tau ELISA of TBS-soluble and insoluble fractions from arginine-supplemented or control mice at 8 months of age; two samples per group failed quality control in the TBS fraction and were excluded. **(L)** Cerebral cortical AT8 immunofluorescence quantification (left) and representative images (right) of control or arginine-treated tau mice at 8 months old; scale bar, 50 µm. Statistics: one-tailed unpaired t-test.

To determine whether arginine supplementation could provide benefit even after the onset of tau pathology, we initiated arginine supplementation at 4 months of age in P301S tau transgenic mice (Fig. 4H). Remarkably, delayed initiation of arginine supplementation still significantly improved memory as assessed by the T maze test (Fig. 4I) and motor performance as assessed by the rotarod, hindlimb, and ledge tests relative to control mice (Fig. 4J). Arginine-treated mice exhibited reduced tau aggregation (Fig. 4K) and decreased hyperphosphorylated tau (AT8) immunoreactivity (Fig. 4L). These results indicate that arginine supplementation ameliorates functional decline and tau pathology in a tauopathy model, supporting a protective role for arginine supplementation across tauopathy, Amyloid-beta, and *APOE4*-driven disease contexts.

### Arginine supplementation drives disease stage-dependent transcriptional programs in AD brain

To determine how arginine supplementation remodels the AD brain at different stages of disease progression, we performed single-nucleus RNA-sequencing (snRNA-seq) of brain hemispheres of *APOE4*;5xFAD mice subjected to either a prevention paradigm, with arginine supplementation initiated at 2 months and brains analyzed at 5 months of age, or a treatment paradigm, with arginine initiated at 6 months and brains analyzed at 8 months of age (Fig. 5A). Across the datasets, we identified major neuronal and glial populations, including excitatory and inhibitory neurons, astrocytes, oligodendrocytes, oligodendrocyte precursor cells (OPCs), microglia, vascular/mural cells, and ependymal cells (Fig. 5B). The relative abundance of major cell populations was largely unchanged by arginine supplementation (Fig. S5A, B).

**Figure 5.**
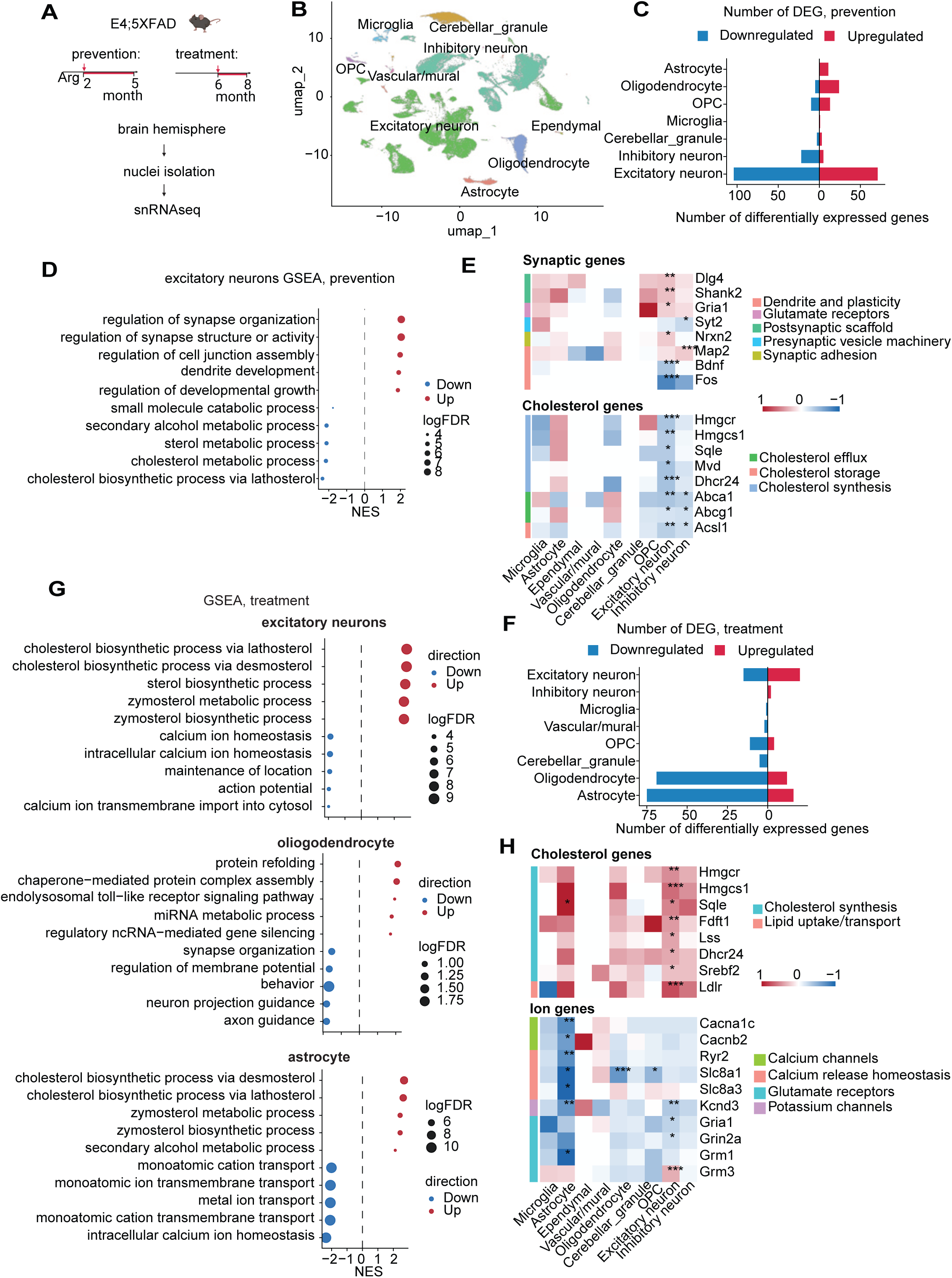
Single-nucleus RNA-sequencing reveals stage-dependent effects of arginine on the brain. **(A)** Schematic of the single-nucleus RNA-sequencing (snRNA-seq) experimental design showing brain collection time points for the arginine-supplementation AD prevention and treatment cohorts in *APOE4*;5xFAD mice. n = 3 per group. **(B)** Uniform manifold approximation and projection (UMAP) plot showing cell populations identified by snRNA-seq. **(C)** Number of differentially expressed (DE) genes in major cell populations following arginine supplementation in the AD prevention cohort. **(D)** Gene Ontology Biological Process gene set enrichment analysis (GSEA) of excitatory neurons from the AD prevention cohort. **(E)** Heatmap showing expression changes in representative genes involved in synaptic and cholesterol-related programs in the AD prevention cohort. **(F)** Number of differentially expressed genes in major cell populations following dietary arginine supplementation in the arginine treatment cohort relative to the control cohort. **(G)** GSEA of excitatory neurons, oligodendrocytes, and astrocytes from the arginine treatment and control cohorts. **(H)** Heatmap showing expression changes in representative cholesterol-related genes and genes governing ion homeostasis and neurotransmitter receptors in the treatment cohort. Differential expression was computed on per-animal pseudobulk counts; *p < 0.05, **p < 0.01, ***p < 0.001.

In the prevention paradigm, arginine supplementation caused altered gene expression that was primarily concentrated in excitatory and inhibitory neurons (Fig. 5C). Gene Set Enrichment Analysis (GSEA) of arginine-supplementation induced transcriptomic programs in excitatory neurons revealed enrichment of pathways related to synapse organization, synaptic structure and activity, dendrite development, and cell-junction assembly (Fig. 5D). Consistent with this, several genes involved in synaptic structure and plasticity, including Dlg4, Shank2, Gria1, Nrxn2, and Map2, were upregulated by arginine supplementation (Fig. 5E). These transcriptomic changes suggest enhanced capacity for synaptic maintenance and remodeling upon arginine supplementation, consistent with the established role of synapse remodeling in brain maturation and AD prevention^33^. Interestingly, expression of the immediate activation marker Fos was reduced, suggesting that arginine supplementation may attenuate aberrant neuronal activation (Fig. 5E). This interpretation is consistent with evidence of neuronal hyperactivity in amyloid-bearing mice and improved cognitive performance after suppression of hippocampal hyperactivity in individuals with amnestic mild cognitive impairment^34,35^. In parallel, cholesterol and sterol biosynthetic pathways were depleted in excitatory neurons of arginine-supplemented mice (Fig. 5D), accompanied by reduced expression of cholesterol biosynthetic genes including Hmgcr, Hmgcs1, Sqle, Mvd, and Dhcr24 (Fig. 5E). In contrast, astrocytes upregulated several cholesterol-associated genes upon arginine supplementation, suggesting that preventive arginine supplementation differentially remodels cholesterol metabolism across neuronal and glial populations (Fig. 5E, S5C). Astrocytes are the primary producers of cholesterol in the adult brain, delivering cholesterol to neurons through APOE-containing lipoproteins to support synapse formation and function, signaling, and membrane integrity^36,37^. Accordingly, dysregulated astrocytic cholesterol metabolism is increasingly implicated in Alzheimer’s disease, where it can alter neuronal function and Aβ accumulation^38,39^. These findings indicate that preventive arginine supplementation primarily induces a program characterized by increased cholesterol biosynthesis in astrocytes, reduced cholesterol synthesis and enhanced synaptic organization in neurons. These findings are consistent with a model whereby preventive arginine supplementation drives astrocytic cholesterol production, benefiting neuronal morphology and function and consequently reducing neuron-intrinsic cholesterol biosynthetic demand^37^.

Arginine supplementation after disease establishment produced a distinct gene expression response, with the largest transcriptomic responses in astrocytes and oligodendrocytes and fewer differentially expressed gene alterations in neurons (Fig. 5F). Cholesterol and sterol biosynthetic pathways were positively enriched in both astrocytes and excitatory neurons (Fig. 5G), with increased expression of genes including Hmgcr, Hmgcs1, Sqle, Fdft1, Lss, Dhcr24, Srebf2, and Ldlr (Fig. 5H). Concomitantly, excitatory neurons showed negative enrichment of calcium homeostasis, ion transport, and action-potential-associated pathways (Fig. 5G), accompanied by reduced expression of Cacna1c, Cacnb2, Ryr2, Slc8a1, Slc8a3, and Kcnd3 (Fig. 5H). These findings are consistent with reduced hyperactivation of neurons under arginine supplementation^34,35^. Additionally, oligodendrocytes showed enrichment of protein-refolding and chaperone-associated programs (Fig. 5G).

Collectively, these data indicate that arginine engages distinct transcriptomic programs depending on disease stage. Preventive arginine supplementation elicits a predominantly neuron-centered response, marked by enhanced synaptic programs and reduced neuronal cholesterol biosynthesis, the latter reflecting a compensatory increase in astrocytic cholesterol pathways. In contrast, arginine supplementation of established disease drives broader glial metabolic remodeling alongside altered neuronal cholesterol and ion-homeostasis programs. The neuronal transcriptomic changes were consistent with enhanced neuronal synaptic remodeling and suppression of neuronal hyperactivation, consistent with the reduced neuronal loss observed in arginine-supplemented mice (Fig. 4E). Thus, although arginine supplementation slows disease progression in both contexts, the cellular programs underlying its protective effects appear stage dependent. These transcriptomic signatures align with pathways implicated in protection against AD pathology and parallel the behavioral improvements and reduced amyloid burden seen in arginine-supplemented mice.

### Arginine supplementation promotes astrocytic cholesterol-dependent amyloid degradation

In addition to the stage-dependent changes in cholesterol-related pathways, our snRNA-seq analysis revealed positive enrichment of an astrocytic Aβ-clearance signature. Several genes contributing to this signature, including Hmgcr, Ldlr, Srebf2, Cyp51 and Apoe, participate in cholesterol metabolism (Fig. 6A), suggesting a potential link between astrocytic cholesterol homeostasis and Aβ clearance. We therefore investigated whether arginine availability could alter astrocytic cholesterol homeostasis and whether these changes could contribute to Aβ handling.

**Figure 6.**
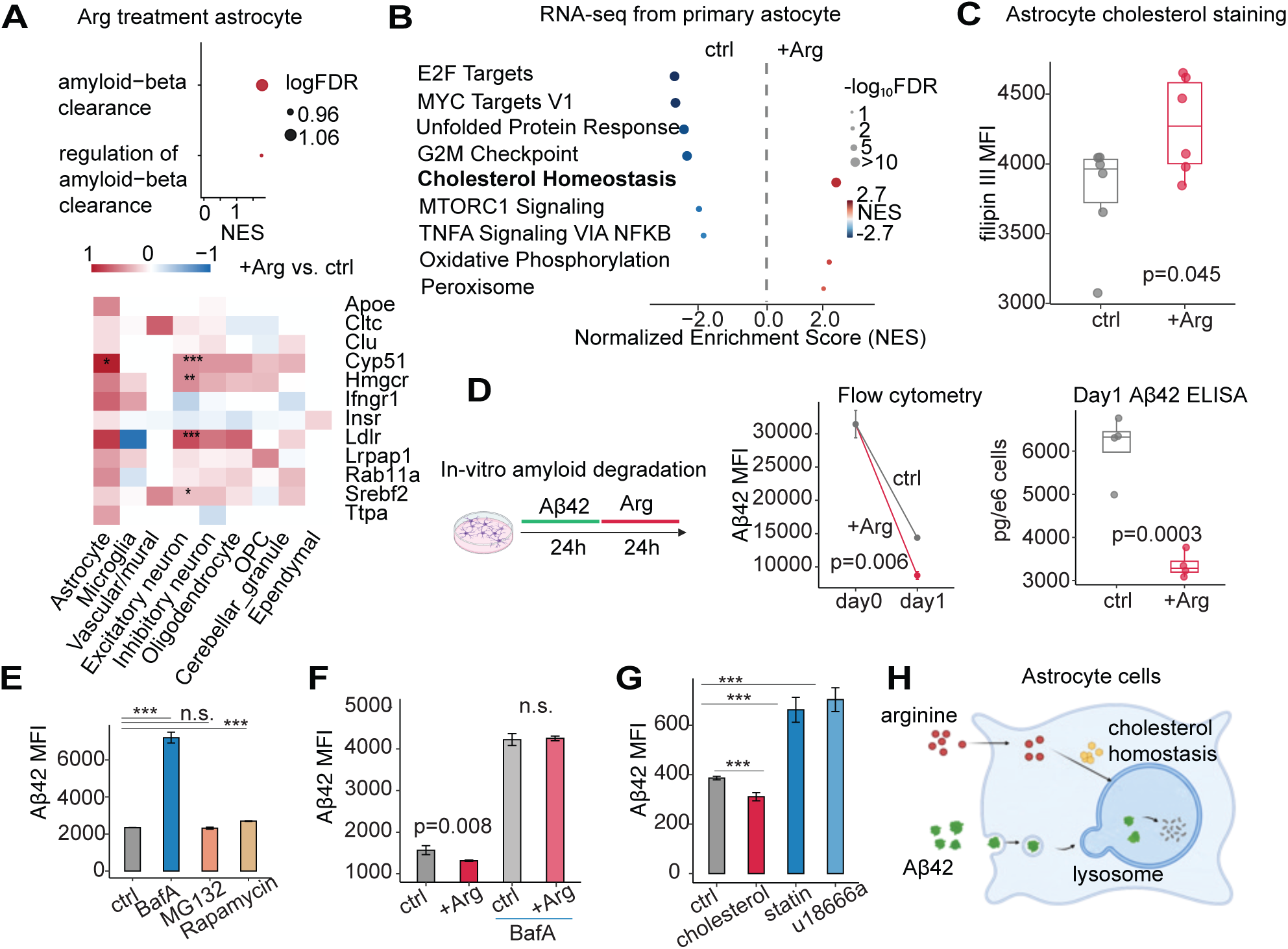
Arginine availability supports cholesterol-related amyloid degradation in astrocytes. **(A)** GSEA of astrocyte snRNA-seq data from the AD treatment cohort showing positive enrichment of amyloid-β (Aβ) clearance pathways upon arginine supplementation, with associated gene expression changes. **(B)** Gene set enrichment analysis using MSigDB Hallmark gene sets of RNA-seq data from primary astrocytes cultured in arginine-free (0 µM) versus arginine-replete (400 µM) medium for 24 h. **(C)** Filipin III staining and flow-cytometric quantification of unesterified cholesterol in primary astrocytes under the same conditions. n = 6 per group. **(D)** Intracellular Aβ degradation in astrocytes preloaded with FAM-conjugated Aβ1–42 for 24 h, washed, and subsequently cultured for a further 24 h in arginine-free (0 µM) versus arginine-replete (400 µM) medium, with flow-cytometric and ELISA-based measurement of residual intracellular Aβ42. n = 4 per group. **(E)** Effects of bafilomycin A1 (BafA), MG132, and rapamycin on intracellular Aβ42 degradation. **(F)** Effect of bafilomycin A1 on the arginine-dependent enhancement of astrocyte-mediated Aβ42 degradation, assessed by flow-cytometric quantification of intracellular Aβ42. **(G)** Effects of cholesterol supplementation, HMG-CoA reductase inhibition by atorvastatin, and Niemann-Pick C1 inhibition by U18666A on astrocyte-mediated Aβ42 degradation, assessed by flow-cytometric quantification of intracellular Aβ42. ***p < 0.001. **(H)** Schematic depicting the conceptual model for arginine-dependent astrocyte-mediated amyloid degradation.

We isolated primary astrocytes from the brains of neonatal mice (Fig. S6A) and cultured them under different arginine concentrations (Fig. S6B). Arginine supplementation did not significantly affect astrocyte viability (Fig. S6B), ruling out viability as a confound. To characterize the transcriptomic programs associated with arginine supplementation, we performed RNA-sequencing of primary astrocytes cultured under arginine-restricted or arginine-fed conditions. Arginine supplementation upregulated gene expression programs associated with cholesterol homeostasis, oxidative phosphorylation, and peroxisomal function (Fig. 6B). These findings were consistent with the snRNA-seq data, in which arginine supplementation increased the expression of cholesterol-related genes that constituted a prominent component of the astrocytic Aβ-clearance signature (Fig. 6A). Consistent with these transcriptomic alterations in cholesterol programs, Filipin III staining revealed increased levels of cellular unesterified cholesterol in arginine-fed astrocytes (Fig. 6C).

We next investigated whether arginine supplementation could impact astrocytic Aβ handling. Arginine supplementation did not significantly impact the uptake of Aβ, as assessed by short-term incubation of astrocytes with pre-aggregated FAM-conjugated human Aβ1–42 peptide (Fig. S6C). We next sought to assess intracellular Aβ degradation independent of uptake. To do this, we preloaded astrocytes with Aβ1–42 aggregates for 24 hours, washed the cells to remove extracellular Aβ, and subsequently chased intracellular Aβ under fed or restricted arginine conditions. Arginine supplementation accelerated the decline in intracellular Aβ levels, resulting in significantly lower Aβ retention during the chase period, as quantified by flow cytometry and Aβ42 ELISA (Fig. 6D). These results indicate that arginine supplementation enhances the post-uptake intracellular clearance of Aβ rather than the initial internalization of Aβ.

To determine whether the observed arginine-supplementation-induced enhancement of Aβ clearance requires lysosomal function, we treated astrocytes with bafilomycin A (BafA), an inhibitor of vacuolar ATPase-dependent lysosomal acidification. BafA impaired Aβ degradation and abolished the difference between control and arginine-fed astrocytes (Fig. 6E–F), indicating that arginine-supplementation-induced Aβ clearance depends on an acidified lysosomal compartment. In contrast, pharmacological proteasomal inhibition by MG132 did not significantly alter Aβ degradation, while mTORC1 inhibition with rapamycin mildly repressed Aβ degradation (Fig. 6E), supporting a predominant role for lysosomal function in arginine-supplementation induced astrocytic Aβ clearance.

Finally, to determine whether cholesterol homeostasis functionally contributes to astrocytic Aβ degradation, we pharmacologically perturbed cholesterol metabolism and intracellular trafficking. Inhibition of HMG-CoA reductase by atorvastatin or disruption of lysosomal and late endosomal cholesterol trafficking by the Niemann-Pick C1 inhibitor U18666A reduced Aβ degradation (Fig. 6G). Conversely, cholesterol supplementation enhanced Aβ degradation by astrocytes (Fig. 6G). Together, these findings suggest that intact cholesterol homeostasis and lysosomal cholesterol handling support astrocytic Aβ clearance. Consistent with recent evidence linking cholesterol availability to lysosomal function during dysfunctional mitochondria clearance^40^, these results support a model in which arginine supplementation promotes astrocytic cholesterol homeostasis and lysosome-dependent Aβ degradation (Fig. 6H), providing a potential mechanism through which arginine supplementation may mitigate AD-associated pathology.

## Discussion

In this study, we report that acute non-neurotropic peripheral infections, including influenza virus and E. coli, can induce tau pathology in the brain. Whereas prior report of infection-associated brain tau phosphorylation was confined to the first 48 hours after inoculation^11^, we find that this pathology persists beyond the acute phase and remains detectable for at least 3 weeks post-infection. Moreover, repeated influenza infections accelerated AD-related pathology and AD-associated behavioral symptoms in *APOE4*;5xFAD mice, suggesting that infection burden may interact with genetic risk to drive disease progression. These findings provide experimental support for epidemiological studies linking infection history to increased dementia risk^1-3^, and for reports that vaccination against several viral pathogens is associated with reduced risk^4,5^. Our data suggest that the early seeds for future neurodegeneration may be planted by infection, and that AD risk assessment should consider infection history as a modifiable exposure that acts alongside fixed genetic risk factors. Furthermore, the latent interval between recovery from infection and the onset of cognitive symptoms may represent a window for therapeutic intervention. These results also underscore the potential value of infection control and vaccination as strategies for AD prevention. We note that an alternative interpretation merits consideration. Phosphorylated tau has recently been reported to possess antimicrobial activity^5^, raising the possibility that acute infection-induced tau phosphorylation is initially protective and becomes maladaptive only when it persists.

Additionally, our findings suggest an orthogonal approach for protecting the AD-susceptible brain during infection. We found that arginine supplementation during infection can suppress AD pathology and behavioral outcomes, and our data indicate that this protection is attributable at least in part to amelioration of infection morbidity. Our studies also reveal benefits for arginine supplementation beyond the context of experimentally induced infection. When initiated before the onset of pathology or after neurodegeneration had begun, arginine supplementation consistently delayed disease progression in both amyloid- and tau-based mouse models of Alzheimer’s disease. Mice administered arginine exhibited improved outcomes across behavioral, histological, and molecular measures. Beyond infection control, arginine enhanced Aβ degradation in pure primary astrocyte cultures, which contain neither pathogens nor an adaptive immune system, demonstrating that arginine acts through at least one infection-independent route. While pathogens endemic to animal facilities such as murine norovirus and Helicobacter spp. could contribute to AD-associated brain pathology over the lifespan, our analyses identify additional mechanisms by which arginine could suppress AD progression. These include enhancement of astrocyte-mediated amyloid clearance and support of neuronal plasticity and neuroprotective programs.

In our single-nucleus gene expression analyses of arginine-treated mouse brains, cholesterol-related changes emerged as a central feature, exhibiting both cell type- and stage-dependent patterns. Notably, brain cholesterol homeostasis was also altered during peripheral infection (Fig. 1A, S2D). Our *in vitro* astrocyte experiments further demonstrated that cholesterol remodeling modulates lysosomal activity and promotes amyloid degradation. Although cholesterol metabolism is tightly linked to brain function, its precise role and therapeutic potential remain to be fully elucidated, given its cell type-specific functions and the compartmentalization of peripheral and central cholesterol pools^36^. Lowering systemic cholesterol may therefore exert opposing effects on the AD-susceptible brain. Therapeutic cholesterol reduction may slow AD progression by reducing atherosclerotic vascular disease^41^, but there is potential for agents that impair brain cholesterol homeostasis to limit the metabolic substrates needed for neuronal repair and maintenance^38^.

In this study, we demonstrate that arginine supplementation ameliorates AD-related symptoms in mice. A recent study reported that arginine can reduce amyloid aggregation *in vitro* and that high-dose arginine supplementation starting at a young age (6% arginine beginning at 5 weeks of age) could modestly reduce amyloid burden in App^NL-G-F^ mice at 6 months^42^. The authors also reported an improvement in Y-maze behavioral phenotype at 9 months, an age at which the authors did not observe significantly different amyloid burden between treated and control groups. These findings are consistent with ours in the amyloid compartment. Our data extend beyond the reported physicochemical mechanism in three respects: we observe benefit at 2% rather than 6% arginine; we observe benefit in tau-only models, in which direct inhibition of amyloid aggregation cannot apply; and we observe benefit when supplementation begins after pathology is established. While arginine may provide physicochemical benefits by directly preventing amyloid aggregation, our findings in both preventive and post-disease-onset treatment paradigms suggest that the impact of arginine on AD extend beyond amyloid formation alone. Our findings uncovered pleiotropic effects of arginine supplementation on AD progression encompassing molecular, cellular, and systemic processes in tau and amyloid models. These effects include enhanced astrocyte-mediated lysosomal Aβ degradation, attenuation of infection-associated tau pathology, and stage-dependent remodeling of neuronal synaptic and ion-homeostasis programs. Moreover, our findings establish a clinically viable dose (2% arginine hydrochloride) that is efficacious for both long-lasting pathological and behavioral outcomes. Given its accessibility, low cost, favorable safety profile, and clinically viable dose efficacy, dietary arginine supplementation at this dose represents a promising strategy that could potentially benefit individuals at risk for AD as well as those with established disease.

### Limitations of the study

While we have focused on mice studies, clinical studies are needed to establish the relevance of these findings to human Alzheimer’s disease. Arginine may also act through additional mechanisms to slow disease progression. Moreover, we have not assessed the impact of the host microbiome on the interaction of arginine and AD progression in SPF mice. Future studies in germ-free or antibiotic-treated mice, or with microbiota transfer, could help establish whether the microbiome interacts with arginine supplementation to mediate phenotypic effects. Finally, our analysis of brain changes following peripheral infection focused on tau phosphorylation. Additional alterations, including metabolic alterations beyond cholesterol homeostasis, may also contribute to the brain’s response to infection.

## Acknowledgments

We thank the Tavazoie lab members for helpful discussions and insightful feedback on prior versions of this manuscript. We thank Dr. Kai Zhang for critical reading and thoughtful suggestions on the manuscript. Q.W. was supported by the National Institutes of Health, NCI Pathway to Independence Award under K00CA253719. L.M.S. was awarded a fellowship from the German Academic Scholarship Foundation (Studienstiftung des deutschen Volkes). S.F.T. is supported by grants from the National Cancer Institute of the National Institutes of Health under award numbers R35CA274446, U54CA261701, R01CA257153, the Marlene Hess Center for Research on Women’s Health and Biomedicine, the Breast Cancer Research Foundation, a Chan Zuckerberg Investigator award, the Weill Cancer Hub East, the Black Family Center for Human Metastasis, and the Stavros Niarchos Foundation (SNF) through a grant to the SNF Institute for Global Infectious Disease Research at The Rockefeller University.

## Author contributions

QW and SFT conceived the study and wrote the manuscript. QW, VI, LMS, BMPV, JHL, and AM conducted experiments. All authors edited and approved the manuscript.

## Data and code availability

Raw and processed single-nucleus RNA sequencing data will be deposited in the Gene Expression Omnibus (GEO). The analysis scripts will be made available in a public repository. The GEO accession number and code repository link will be provided once available.

## Methods

### Animal studies

All animal experiments were conducted in accordance with protocol approved by the Institutional Animal Care and Use Committee (IACUC) at The Rockefeller University. Mice were age- and sex-matched; littermates were used when possible, and animals were randomized to each experimental cohort. No statistical methods were used to predetermine sample sizes. Mouse strains used in this study included humanized APOE3 (homozygous, #039776), APOE4 (homozygous, #027894), Tau P301S (heterozygous, #008169), Arg1flox(#008817), LysMcre (#004781) mice were all obtained from The Jackson Laboratory (Bar Harbor, ME, USA). The mouse strain 5xFAD B6.Cg-Tg(APPSwFlLon,PSEN1*M146L*L286V)6799Vas/Mmjax, RRID: MMRRC_034848-JAX, was obtained from the Mutant Mouse Resource and Research Center (MMRRC) at The Jackson Laboratory, an NIH-funded strain repository, and was donated to the MMRRC by Robert Vassar, Ph.D., Northwestern University. *APOE3*;5xFAD and *APOE4*;5xFAD mice were generated by crossing the respective APOE lines with 5xFAD mice. *Arg1*^fl/fl^*LysM*-Cre^+/-^ or littermates control *Arg1*^fl/fl^*LysM*-Cre^-/-^ mice were generated by crossing Arg1^flox^ animals with LysM-Cre animals. For dietary interventions, mice in the treatment groups received 2% L-arginine hydrochloride (Sigma-Aldrich, #181003) dissolved in drinking water. Male mice were primarily used because they exhibit earlier and more severe disease progression; female mice were also included in the arginine treatment experiments. For E.coli injection, 100 µL of E.coli (ATCC #12014) suspension was i.p. injected, with 1e8 bacteria per mouse.

### Behavioral Testing

Behavioral experiments were conducted at The Rockefeller University Animal Behavior Core. **Spontaneous T-Maze Test**: Mice were placed in the T-maze for 4–6 trials to choose between the left and right arms. The alternation ratio was calculated as: Alternation Ratio =Number of actual alternations/(Total trials−1). **Novel Object Recognition Test:** Mice were tested in a clear 50 × 50 × 40 cm arena using LEGO units of different shapes and colors as objects. Each session consisted of a 5-minute familiarization phase and a 5-minute testing phase, separated by a 150-minute interval. The discrimination ratio was calculated as: Discrimination Ratio = (Time spent with novel object− Time spent with familiar object)/Total exploration time. Exploration time was scored when the mouse was facing the object with its nose within 2 cm of the object. **Rotarod Test**: Motor coordination was assessed using a Digital Rota Rod Apparatus (4-compartment). Constant rotation speeds of 50 rpm for young mice and 30 rpm for mice ≥8 months were used. Each mouse was tested in three consecutive trials, and the average latency to fall was calculated. **Hindlimb and Ledge Tests**: These assays were performed and scored as previously described ^43^; higher scores mean worse motor ability. For all behavioral tests, mice were habituated to the testing room for at least one hour before the experiments. Testing and data quantification were performed by two independent researchers blinded to the experimental groups to minimize bias.

### Thio-S staining

Mice were intracardially perfused with 10 ml PBS to remove intravascular blood cells, after which the perfused brains were collected. One hemisphere from each mouse was fixed in 4% paraformaldehyde for 24 hours, rinsed twice in 70% EtOH, and subsequently stored in 70% EtOH at 4°C for up to one week. Fixed hemispheres were submitted to the Laboratory of Comparative Pathology at Memorial Sloan-Kettering Cancer Center, where they were sectioned into 5 μm coronal or sagittal slices using a rotary microtome (Leica). Hippocampal regions (mouse coronal atlas, P56; ten sections per mouse) were mounted onto microscope slides (Fisher Scientific).

For Thio-S staining, slides were deparaffinized in xylene and rehydrated through a graded ethanol series (100%, 95%, 80%, and 70% EtOH; 5 minutes each). Following rehydration, slides were washed with 1× PBS-T to remove residual ethanol and stained in 0.06% Thio-S (in PBS) for 8 minutes. Sections were then briefly washed in 80% ethanol (1 minute), followed by 5 minutes in PBS-T. After counterstaining with DAPI (1 µg/ml) for 4 minutes and a final PBS-T wash, sections were mounted and coverslipped with ProLong Gold mounting medium (Cell Signaling). Two sections per animal were quantified and averaged to determine Thio-S positive plaque counts.

### Immunofluorescence staining

Immunofluorescence analysis was performed as previously described^22^ The brain tissue was fixed in 4% paraformaldehyde for 24h at room temperature, embedded in paraffin, and sectioned in 4-μm-thick slices. Sections were deparaffinized and rehydrated, then subjected to immunofluorescence staining with either anti-NeuN antibody (EMD Millipore Corp, #ABN90, 1:500), Anti-Iba1 (FujiFilm, #019-19741, 1:500), Anti-PhosphoTau(AT8) (Invitrogen, #MN1020, 1:250), Anti-GFAP (Invitrogen, #13-0300, 1:500) at 4 °C overnight, followed by incubation with a secondary antibody in 5% goat serum in PBS: AF488-conjugated anti-guinea pig (1:400, Invitrogen, #A11073), AF555-conjugated anti-guinea pig (1:400, Abcam, #ab150186), AF555-conjugated anti-mouse (1:400, Invitrogen, #A28180), AF350-conjugated anti-mouse (1:400, Invitrogen, #A31552), AF488-conjugated anti-rat (1:400, Invitrogen, #A11006) for 1 hour. Slides were washed with PBS and nuclei were stained with DAPI (0.5µg/mL, SigmaAldrich, #28718-90-3) before mounting with Prolong Gold (Thermo Fisher). Images for quantification purposes were acquired using a Zeiss Axioscope 5 confocal microscope at 10× objective. Images were quantified using Fiji. Representative images were acquired using Zeiss LSM-980 at 20× objective

### RNA-seq and snRNA-seq

RNA-seq was conducted and analyzed with the Plasmidsaurus RNA-seq service, with mouse frontal part of the hemisphere. For snRNA-seq, the nuclei were prepared from mouse hemisphere following the protocol^44^ with minor modifications. Tissue was gently homogenized using a Dounce homogenizer with 10 strokes using the loose pestle followed by 10 strokes using the tight pestle. The homogenate was sequentially filtered through 100-μm and 40-μm cell strainers and washed with nuclei wash buffer. Myelin and cellular debris were removed by centrifugation through a 30% iodixanol cushion at 4,300 × g for 18 min with the brake turned off. The resulting nuclei pellet was washed again with nuclei wash buffer, counted, and processed using the Parse Single Nuclei Fixation Kit according to the manufacturer’s protocol. Fixed nuclei were subsequently used for library construction with the Parse Evercode WT v3 kit following the manufacturer’s instructions. Differential expression between arginine-supplemented and control was tested for each cell type with DESeq2^45^ on pseudobulk counts, made by summing raw counts per animal within each cell type. For each cell type, genes were then ranked by their DESeq2 Wald statistic, keeping the entry with the largest absolute statistic for duplicated gene symbols. These ranked lists were tested for Gene Ontology Biological Process enrichment with the gseGO function in clusterProfiler^46^, using the fgsea algorithm, org.Mm.eg.db annotations, gene sets of 10–500 genes and Benjamini–Hochberg correction, with an adjusted p < 0.05 counting as significant.

### ELISA

Aβ40 and Aβ42 levels were measured using R&D Systems ELISA kits DAB140B and DAB142, respectively. Human Total tau levels were measured using BioLegend ELISA MAX™ Deluxe Set Human Total Tau. Frontal hemisphere brain tissue was sequentially extracted to obtain soluble and insoluble Aβ fractions. Briefly, tissue was homogenized with bead disruptor in 10 volumes of TBS containing protease inhibitors, based on tissue weight. Homogenates were centrifuged to collect the TBS-soluble fraction. The remaining insoluble pellet was resuspended in 95% formic acid and sonicated to extract insoluble Aβ. Formic acid extracts were neutralized by 1:20 dilution in 1M Tris-HCl, pH 8.0. Aβ40 and Aβ42 concentrations in soluble and insoluble fractions were then quantified by ELISA according to the manufacturer’s instructions.

### Primary astrocyte isolation

The primary astrocyte was isolated as described before^47^, based on differential adhesion properties of glial cell populations. Briefly, brains from postnatal day 0–3 (P0–P3) pups were collected, minced into small pieces, and digested with trypsin and DNase I in HBSS for 20 min at room temperature. The digestion mix was pipetted 20-30 times with 1ml tips to generate a single-cell suspension. Cells were cultured in poly-L-lysine-coated T75 flasks in DMEM supplemented with 10% FBS and penicillin/streptomycin. After establishment of mixed glial cultures, cell populations were further separated based on differential adhesion to bacterial-grade Petri dishes. OPCs were removed first by DNase I treatment and shaking. Microglia preferentially adhered to the Petri dishes, whereas astrocytes remained in suspension. The resulting purified astrocytes were collected and used for experiments within 2 weeks.

### Cell treatment

Arginine supplementation for astrocyte cells was done as described before^22^, with 400 µM L-arginine or arginine-free DMEM treatment for 24 h. 5-FAM-Ab1-42 human was dissolved in anhydrous DMSO and aliquoted. The peptide was pre-aggregated in dPBS at 4 °C overnight before adding to the cells at 5ug/ml in DMEM with 10%FBS. Baf.A was added at 5nM, MG132 was added at 2uM, and rapamycin was added at 10nM. MβCD-cholesterol was added at 50ug/ml. Atorvastatin was added at 10uM, and U18666A was added at 5uM. The drugs were added in parallel with arginine treatment for 24 h.

### Flow cytometry

For cultured cells, cells were trypsinized and resuspended in staining buffer (dPBS, 2% FBS, 1 mM EDTA). Staining was performed according to standard protocols, and data were collected and analyzed with an Attune flow cytometer. Median fluorescence intensity was calculated for each sample. The following antibodies were used for flow staining: mouse MHC Class II (I-A/I-E), ThermoFisher #11-5321-82; anti-human HLA-DR, DP, DQ Antibody, BioLegend #361715. For cholesterol staining with filipin III, cells were fixed with fresh 4% PFA for 15min at room temperature, then stained with filipin III (Cayman Chemical Company, #70440) 50ug/ml for 45min.

### Western Blot

Cell lysates were prepared using RIPA buffer with protease inhibitors (Thermo Scientific, #8159680747). Mouse tissues (∼5-10 mg) were homogenized in a 200 μL RIPA buffer using a bead disruptor. Protein samples (10-20 μg) were separated by NuPAGE 4-12% Bis-Tris gels, transferred onto PVDF membranes, and blocked with 5% non-fat milk or 5% BSA (phospho-sensitive species). Primary antibodies were incubated overnight at 4°C, followed by HRP-conjugated secondary antibodies (1:5,000, goat anti-mouse IgG, #A21422, Fisher Scientific; 1:10,000, goat anti-rabbit IgG, #656120, Fisher Scientific). Signal was developed using ECL reagent (Thermo Fisher, 32106) and quantified using Fiji. The following primary antibodies were utilized: HSC-70 (1:10,000; #sc-7298, Santa Cruz Biotechnology), HPRT1 (1:4000, #15059-1-AP, Proteintech), Beta-tubulin (mouse, 1:8,000, #TA503129S, OriGene), P-stat1 (Y701)(rabbit, 1:1000, #9167, Cell Signaling), Stat1 (rabbit, 1:1000, #9172, Cell Signaling), Vinculin (mouse, 1:4000, #66305-1-PBS, ProteinTech), Phospho-Tau (AT8)(mouse, 1:1000, #MN1020, Invitrogen), Phospho-Tau (AT100 - Thr212, Ser214)(mouse, 1:1000, #MN1060, Invitrogen), Phospho-Tau (s396) (rabbit, 1:2000, #ab109390, Abcam), Phospho-Tau (AT270 - Thr181)(mouse, 1:1000, #MN1050, Invitrogen), Tau (rabbit, 1:4000, #10274-1-AP, ProteinTech).

## Figure legend

**Fig S1. Arginine-dependent regulation of antigen presentation and peripheral infection-associated brain pathology**

**(A)** Body weight quantification of 8-week-old male C57BL/6J mice following influenza infection (n = 4 per group). **(B)** Thio-S staining of cortex from control and influenza-infected brains. n = 4; n.s., not significant. **(C)** Body-weight quantification and brain lysate Western blot analysis from influenza-infected 8-week-old female C57BL/6J mice receiving different dietary arginine conditions. (n = 5 per group). **(D)** Arginine codon usage across all genes in the murine genome, MHC-I genes, and MHC-II α- and β-chain genes. The MHC-II β chain is enriched for arginine codons to a degree comparable with MHC-I, whereas the α chain is not. **(E)** Flow cytometry analysis of cell-surface MHC-II expression in mouse bone marrow-derived dendritic cells under arginine-fed (400 µM) or arginine-restricted (0 µM) conditions. n =2; *p < 0.05.

**Fig. S2 Peripheral E. coli infection induces persistent brain changes.**

**(A)** Body weight of E. coli-infected 7-week-old male C57BL/6J mice over 21 days post-infection. **(B)** Body weight quantification and Aβ42 ELISA of TBS-soluble and insoluble brain fractions, **(C)** Western blot for phospho-tau AT8, Ser396, total Tau and Stat1, with Vinculin as a loading control, and **(D)** gene set enrichment analysis of frontal hemisphere RNA-seq data using MSigDB Hallmark gene sets, all from E. coli-infected 20-week-old male APOE4;5xFAD mice at day 21 post-infection. n = 4.

**Figure S3. Early dietary arginine supplementation preserves cognitive and motor function in *APOE4*;5xFAD and P301S mice**

**(A)** Schematic depicting the arginine supplementation experimental design for the AD prevention paradigm in *APOE4*;5xFAD mice, with treatment initiated at 7 weeks and continued until mice were either 6 or 10 months of age. **(B)** NOR discrimination ratio at 6 months. **(C)** Spontaneous T-maze alternation ratio at 6 months. **(D)** Rotarod latency at 6 months. **(E)** Spontaneous T-maze alternation ratio at 10 months of age. **(F)** Rotarod performance at 10 months. **(G–H)** Ledge test and hindlimb clasping score, respectively, at 10 months of age; higher scores indicate worse motor performance. **(I)** Rotarod performance, ledge test, and hindlimb clasping assessment of P301S tauopathy control or arginine-supplemented mice at 7 months of age. Statistics: one-tailed unpaired t test.

**Fig S4. Behavioral deficits and amyloid pathology in 5xFAD mice prior to arginine treatment**

**(A)** Baseline amyloid burden prior to treatment initiation, quantified as Thio-S-positive plaque number in the hippocampus, reveals elevated plaques in APOE4;5xFAD mice relative to control APOE4 mice. Representative images shown (right). N = 10 per group. **(B)** Baseline rotarod performance before treatment initiation reveals impaired motor coordination in APOE4;5xFAD mice relative to control mice. N = 36 per group.

**Figure S5. Additional characterization of stage-dependent transcriptional responses to arginine supply**

**(A, B)** Relative proportions of major cell populations identified by snRNA-seq in control and arginine-supplemented mice from the prevention (A) and treatment (B) cohorts. **(C)** Gene set enrichment analysis (GSEA) of astrocytes from the brains of mice in the AD prevention cohorts.

**Fig. S6 Effects of arginine availability on astrocyte viability, amyloid uptake, and inflammatory profiles**

**(A)** Flow cytometry showing ACSA-2 cell-surface expression on astrocytes isolated from newborn mice. **(B)** Viability of primary astrocytes isolated from neonatal mouse brains and cultured in arginine-free (0 µM) versus arginine-replete (400 µM) medium. **(C)** Flow-cytometric quantification of Aβ uptake by primary astrocytes cultured in arginine-free (0 µM) or arginine-replete (400 µM) medium for 24 h and subsequently incubated with pre-aggregated, FAM-conjugated Aβ42 for 6 h.

