## Supplementary figures and images for "Arginine supplementation gates infection-induced brain tau pathology and suppresses Alzheimer’s progression in multiple mouse models"

### Supplementary figures

#### Fig. S1

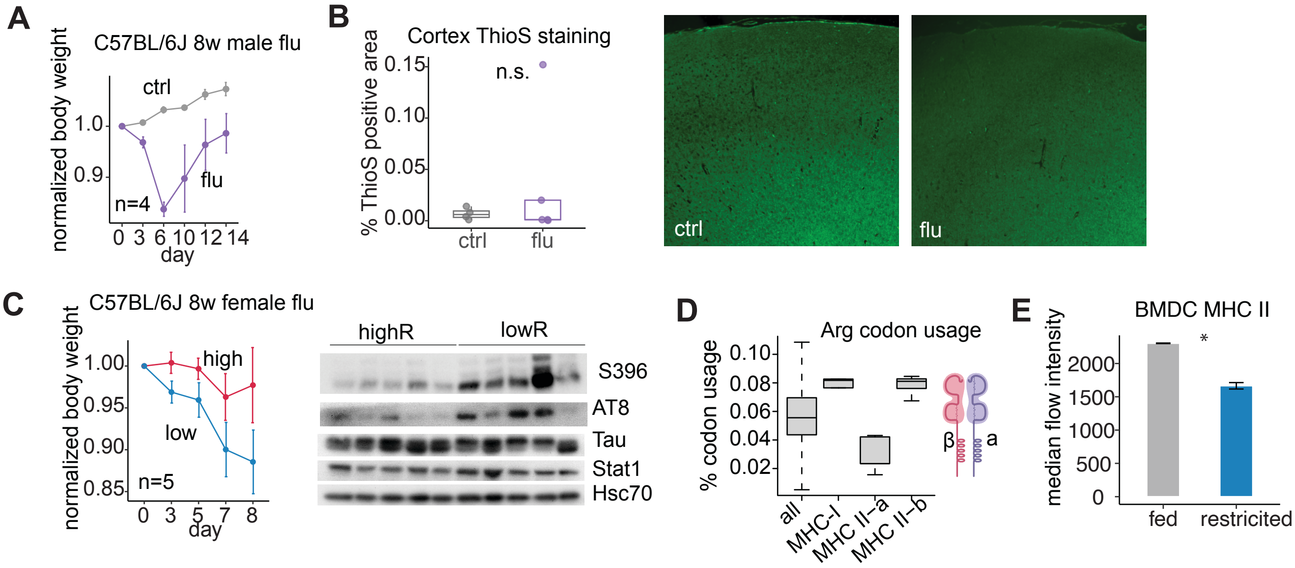


A
C57BL/6J 8w male flu
normalized body weight
1.0
0.9
ctrl
flu
n=4
0 3 6 10 12 14
day
B
Cortex ThioS staining
% ThioS positive area
0.15
0.10
0.05
0.00
n.s.
ctrl
flu
ctrl
flu
C
C57BL/6J 8w female flu
normalized body weight
1.00
0.95
0.90
0.85
high
low
n=5
0 3 5 7 8
day
highR
lowR
S396
AT8
Tau
Stat1
Hsc70
D
Arg codon usage
% codon usage
0.10
0.08
0.06
0.04
0.02
all
MHC-I
MHC II−a
MHC II−b
β
a
E
BMDC MHC II
median flow intensity
2000
1500
1000
500
0
*
fed
restricited

#### Fig. S2

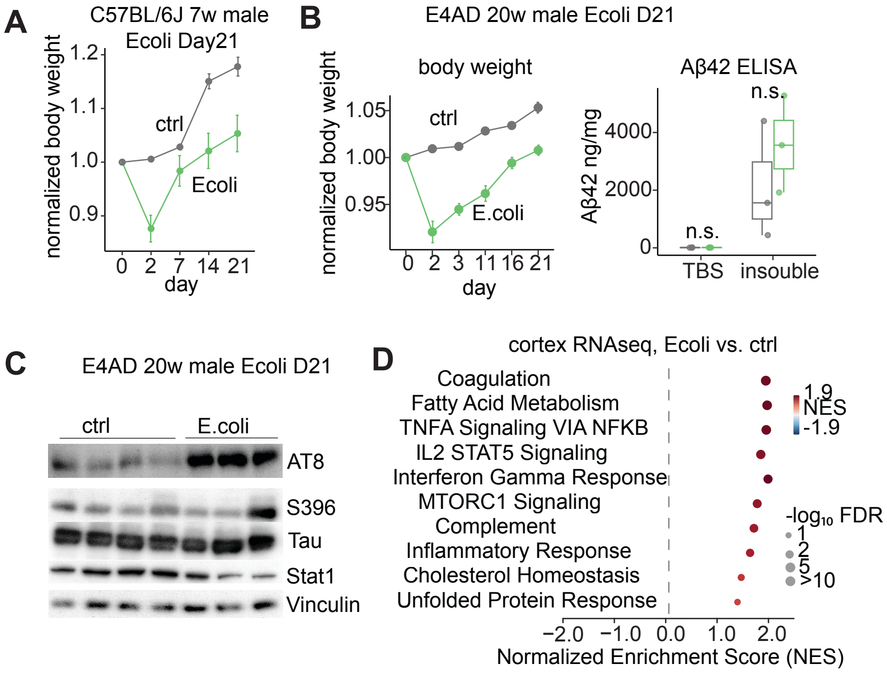


A
C57BL/6J 7w male
Ecoli Day21
normalized body weight
1.2
1.1
1.0
0.9
ctrl
Ecoli
0 2 7 14 21
day
B
E4AD 20w male Ecoli D21
body weight
normalized body weight
1.05
1.00
0.95
ctrl
E.coli
0 2 3 11 16 21
day
Aβ42 ELISA
Aβ42 ng/mg
4000
2000
0
n.s.
n.s.
TBS
insouble
C
E4AD 20w male Ecoli D21
ctrl
E.coli
AT8
S396
Tau
Stat1
Vinculin
D
cortex RNAseq, Ecoli vs. ctrl
Coagulation
Fatty Acid Metabolism
TNFA Signaling VIA NFKB
IL2 STAT5 Signaling
Interferon Gamma Response
MTORC1 Signaling
Complement
Inflammatory Response
Cholesterol Homeostasis
Unfolded Protein Response
1.9
NES
-1.9
$-\log_{10}$ FDR
1
2
5
>10
−2.0 −1.0 0.0 1.0 2.0
Normalized Enrichment Score (NES)

#### Fig. S3

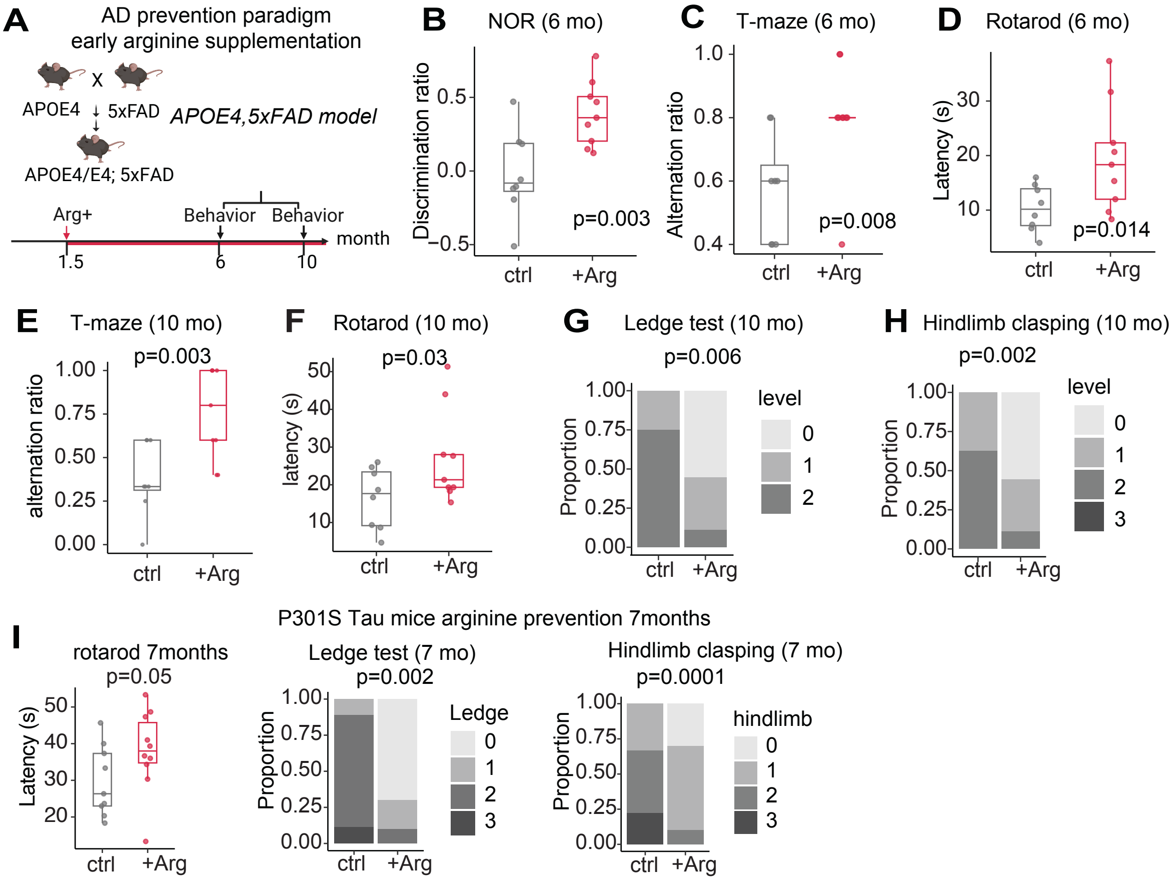


A
AD prevention paradigm
early arginine supplementation
X
APOE4
5xFAD
APOE4,5xFAD model
APOE4/E4; 5xFAD
Arg+
Behavior
Behavior
month
1.5
6
10
B
NOR (6 mo)
Discrimination ratio
0.5
0.0
−0.5
p=0.003
ctrl
+Arg
C
T-maze (6 mo)
Alternation ratio
1.0
0.8
0.6
0.4
p=0.008
ctrl
+Arg
D
Rotarod (6 mo)
Latency (s)
30
20
10
p=0.014
ctrl
+Arg
E
T-maze (10 mo)
p=0.003
alternation ratio
1.00
0.75
0.50
0.25
0.00
ctrl
+Arg
F
Rotarod (10 mo)
p=0.03
latency (s)
50
40
30
20
10
ctrl
+Arg
G
Ledge test (10 mo)
p=0.006
Proportion
1.00
0.75
0.50
0.25
0.00
ctrl
+Arg
level
0
1
2
H
Hindlimb clasping (10 mo)
p=0.002
Proportion
1.00
0.75
0.50
0.25
0.00
ctrl
+Arg
level
0
1
2
3
I
P301S Tau mice arginine prevention 7months
rotarod 7months
p=0.05
Latency (s)
50
40
30
20
ctrl
+Arg
Ledge test (7 mo)
p=0.002
Proportion
1.00
0.75
0.50
0.25
0.00
ctrl
+Arg
Ledge
0
1
2
3
Hindlimb clasping (7 mo)
p=0.0001
Proportion
1.00
0.75
0.50
0.25
0.00
ctrl
+Arg
hindlimb
0
1
2
3

#### Fig. S4

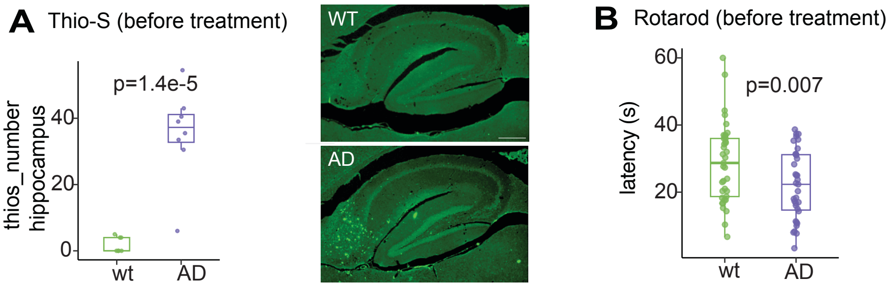

A Thio-S (before treatment)
thios_number hippocampus
40
20
0
p=1.4e-5
wt
AD
WT
AD
B Rotarod (before treatment)
latency (s)
60
40
20
p=0.007
wt
AD

#### Fig. S5

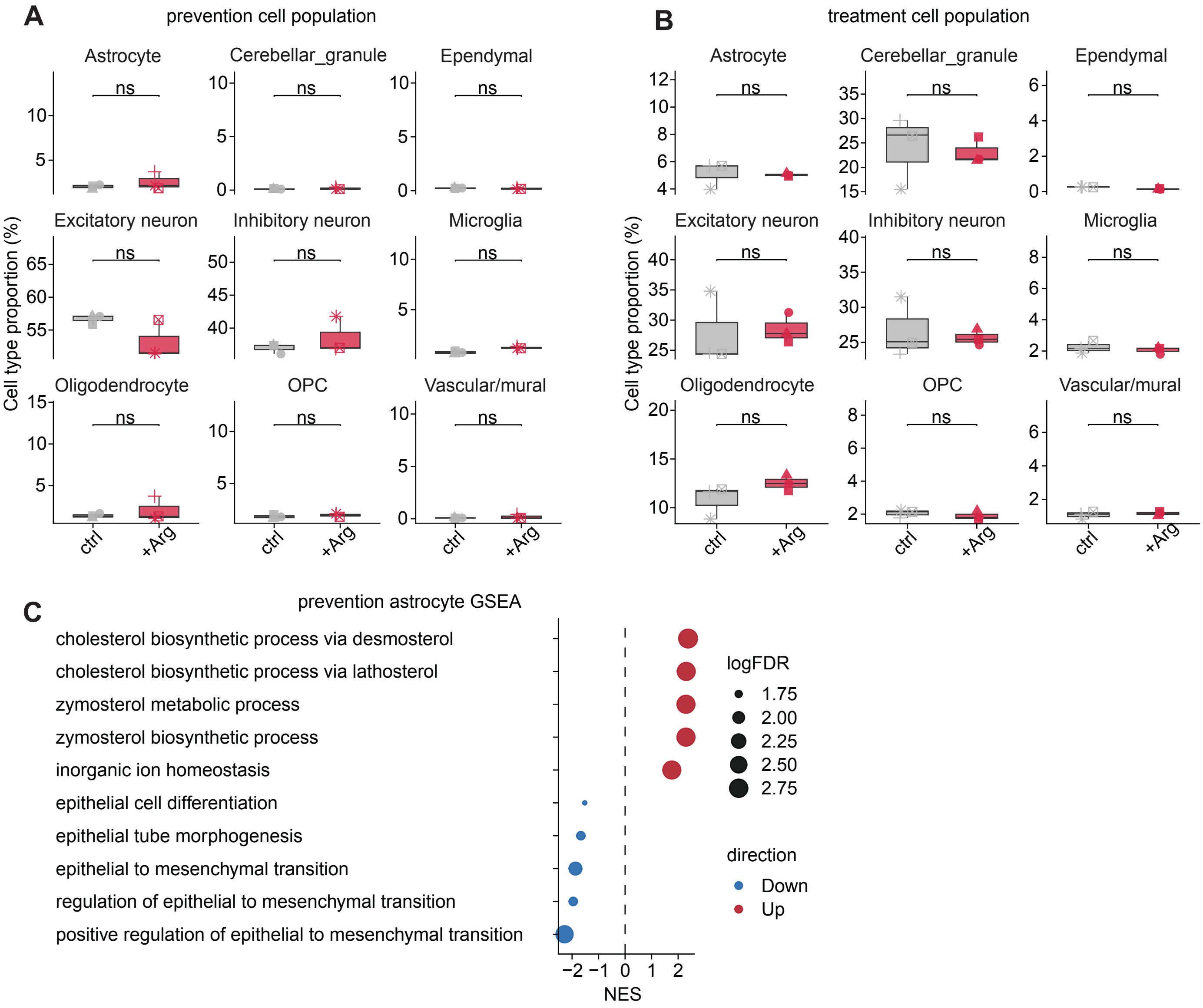

A
prevention cell population
Cell type proportion (%)
Astrocyte
10
5
ns
Cerebellar_granule
10
5
0
ns
Ependymal
10
5
0
ns
Excitatory neuron
65
60
55
ns
Inhibitory neuron
50
45
40
ns
Microglia
10
5
ns
Oligodendrocyte
15
10
5
ns
ctrl
+Arg
OPC
10
5
ns
ctrl
+Arg
Vascular/mural
10
5
0
ns
ctrl
+Arg
B
treatment cell population
Cell type proportion (%)
Astrocyte
12
10
8
6
4
ns
Cerebellar_granule
35
30
25
20
15
ns
Ependymal
6
4
2
0
ns
Excitatory neuron
40
35
30
25
ns
Inhibitory neuron
40
35
30
25
ns
Microglia
8
6
4
2
ns
Oligodendrocyte
20
15
10
ns
ctrl
+Arg
OPC
8
6
4
2
ns
ctrl
+Arg
Vascular/mural
6
4
2
ns
ctrl
+Arg
C
prevention astrocyte GSEA
cholesterol biosynthetic process via desmosterol
cholesterol biosynthetic process via lathosterol
zymosterol metabolic process
zymosterol biosynthetic process
inorganic ion homeostasis
epithelial cell differentiation
epithelial tube morphogenesis
epithelial to mesenchymal transition
regulation of epithelial to mesenchymal transition
positive regulation of epithelial to mesenchymal transition
−2 −1 0 1 2
NES
logFDR
1.75
2.00
2.25
2.50
2.75
direction
Down
Up

#### Fig. S6

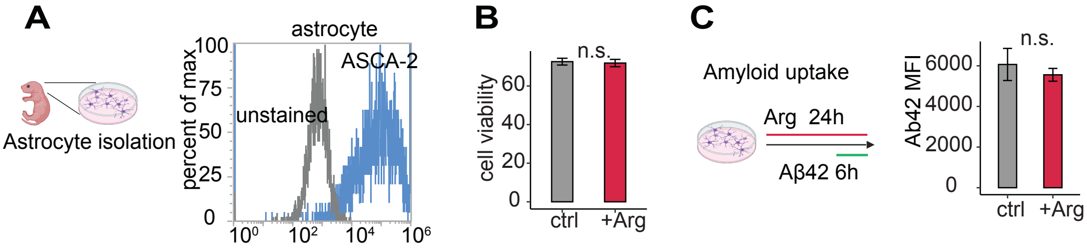


A
Astrocyte isolation
astrocyte
percent of max
100
75
50
25
0
unstained
ASCA-2
$10^0$
$10^2$
$10^4$
$10^6$
B
cell viability
60
40
20
0
n.s.
ctrl
+Arg
C
Amyloid uptake
Arg 24h
Aβ42 6h
Ab42 MFI
6000
4000
2000
0
n.s.
ctrl
+Arg
